# Haldane Lifeforms 2.0: An Integrated Offline Desktop Workstation for Reproducible Codon-Aware Phylogenetics, Molecular Construct Design, and Capillary Trace Verification

**DOI:** 10.64898/2026.12.10.772940

**Authors:** Sylar Robert Jones, Thiaré Quintero

## Abstract

**Motivation:** Experimental workflows in molecular evolution, ancestral protein engineering, and viral amplicon surveillance routinely progress from multiple sequence alignment and maximum-likelihood (ML) phylogenetic inference directly to plasmid construct design, oligonucleotide synthesis, and Sanger capillary chromatogram verification. Executing these consecutive stages across disconnected command-line binaries and standalone plasmid viewers discards intermediate provenance metadata and frequently introduces genetic-code mismatches, origin-spanning coordinate shifts, unflagged Dam/Dcm methylation blocks, inflated 5’-tailed primer melting temperatures, or cross-reactive Type IIS overhangs.

**Results:** We present Haldane Lifeforms (v2.0.4), an offline 64-bit Windows workstation uniting an evolutionary process supervisor (Haldane PhyloLab, encapsulating native binaries of `MAFFT v7.526`, `IQ-TREE 3`, and `ASTRAL-IV` inside SHA-256-verified SQLite `.hgl` archives) with a zero-based circular molecular engineering engine (Genetics Lab, parsing GenBank, EMBL, FASTA, binary SnapGene `.dna`, and four-channel Applied Biosystems ABIF `.ab1` traces) across a shared inter-process memory bridge. Evaluated across an automated verification matrix of 688 reference tests, Haldane Lifeforms achieved 100% coordinate and feature parity with Biopython `SeqIO` across origin-spanning circular plasmids, exact agreement with SantaLucia/Owczarzy nearest-neighbor 3’-footprint primer thermodynamics and Potapov 256×256 T4 DNA ligase overhang fidelity products, and invariant bipartition support transport under outgroup rerooting. On empirical vertebrate mitochondrial `MT-CO1` coding sequences, vector `pDEMO` (2,548 bp), insert `test_gene` (408 bp), and mutant capillary trace `test_gene_clon_mutante.ab1` (520 bp, mean Phred 41.1), the workstation reconstructed hominid ancestral states (96.6% mean posterior probability), rejected internal `XhoI` cleavage and Dam-blocked `BclI` sites, designed matched `BamHI + HindIII` primers (3’ *T*_*m*_ = 64.3 °C / 64.5 °C), and isolated a single missense substitution (`c.173G>A` ; `p.Cys58Tyr` at Phred Q44) across circular origin 0.

**Availability and Implementation:** Haldane Lifeforms v2.0.4 is freely available for academic and educational use via Microsoft Store (`9NQK649KJ2ZL`); archival metadata and benchmark datasets (CC-BY 4.0) are deposited at Zenodo (DOI: 10.5281/zenodo.24986661) alongside two zero-upload client-side browser utilities at https://haldanegenomics.com/ab1-viewer/ and https://haldanegenomics.com/golden-gate/.

## 1. Introduction

Phylogenetic inference and recombinant vector construction frequently constitute consecutive analytical phases of a single experimental study. In ancestral enzyme resurrection, empirical-Bayes marginal ancestral sequence reconstruction (ASR) yields posterior amino-acid distributions at internal phylogenetic nodes that must be reverse-translated, screened against host restriction and methylation constraints, and cloned into expression plasmids [1]. Analogous coupling arises in viral diagnostic surveillance when newly sequenced clinical isolates are aligned against reference clades to audit whether diagnostic PCR oligonucleotides remain thermodynamically stable across emerging lineages, as well as in undergraduate molecular biology laboratories where requiring students to configure Unix command-line toolchains prior to plasmid design introduces avoidable instructional friction.

Mature open-source command-line engines solve the core evolutionary problems accurately: `MAFFT` for multiple sequence alignment [2], `IQ-TREE` with `ModelFinder` for substitution model selection, ultrafast bootstrap, site concordance factors, and marginal ASR [3,5,6], and `ASTRAL-IV` for quartet-based species-tree reconciliation under incomplete lineage sorting [4]. However, bridging these command-line outputs into wet-bench construct assembly exposes four recurring failure modes: (i) lost command-line flags and unrecorded input digests months after tree estimation; (ii) translation of vertebrate mitochondrial coding records under the standard nuclear code rather than NCBI Table 2, creating spurious premature stop codons at conserved `TGA` tryptophan positions; (iii) evaluation of PCR primer melting temperature (*T*_*m*_) over an entire 5’-tailed restriction or Gibson oligonucleotide rather than its initial 3’ template-annealing footprint; and (iv) institutional data-governance policies in hospitals and biotechnology laboratories that prohibit uploading unpublished constructs or patient amplicons to multi-tenant cloud platforms. Here we report the mathematical models, cryptographic provenance architecture, deterministic verification matrix, and empirical benchmark results of Haldane Lifeforms v2.0.4.

## 2. Materials and Methods

### 2.1 Phylogenetic Process Supervision and Concordance Estimation

Haldane Lifeforms executes on Electron for 64-bit Windows 10 (1809+) and Windows 11 with `runAsNode` disabled, ASAR bundle integrity enforcement active, and context-isolated preload bridges. Haldane PhyloLab supervises native x64 binaries of `MAFFT v7.526`, `IQ-TREE 3`, and `ASTRAL-IV` using `N - 1` logical CPU threads by default, terminating the complete Windows child process tree upon cancellation and resuming interrupted ML searches from `.ckp.gz` checkpoints only after verifying SHA-256 digests of the input FASTA records. Prior to alignment, an orientation scanner evaluates k-mer strand concordance against the batch reference to flag reverse-complemented sequences and supports amino-acid alignment with exact codon back-translation across NCBI genetic codes. Standard single-locus runs invoke Bayesian Information Criterion (BIC) model selection [5], UFBoot2 with `--bnni` hill-climbing [6], and SH-aLRT [7]:

~~~
mafft --thread 7 --localpair --maxiterate 1000 input_curated.fasta > aligned.fasta
iqtree3 -s aligned.fasta -m MFP -B 2000 --bnni --alrt 1000 --scf 100 -asr -nt 7
~~~

Because bootstrap proportions can saturate at 100% in concatenated multi-locus matrices despite underlying gene-tree conflict, PhyloLab computes quartet site concordance factors (`sCF`) [3] alongside `ASTRAL-IV` coalescent species trees [4]:

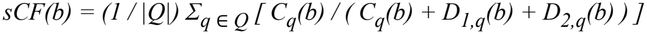

where *Q* denotes quartets sampled around internal branch *b, C*_*q*_*(b)* counts decisive parsimony-informative sites supporting bipartition *b*, and *D*_*1,q*_*(b), D*_*2,q*_*(b)* count decisive sites supporting the two discordant quartet topologies. Outgroup rerooting operates via an adjacency-preserving unrooted edge transport algorithm so split-attached labels (UFBoot2, SH-aLRT, gCF, sCF) remain topologically invariant across arbitrary root placements. Completed projects are stored in single-file SQLite `.hgl` containers recording full CLI arguments, execution timestamps, and SHA-256 content hashes.

### 2.2 Circular Coordinate Indexing, Nearest-Neighbor Thermodynamics, and T4 Ligase Fidelity

Genetics Lab represents circular and linear DNA molecules in zero-based half-open intervals `[start, end)` modulo plasmid length *L*, preserving segmented coding sequences (`join(…)`) and features spanning origin index 0 across restriction digestion, virtual rotation, and scarless assembly. For Type IIS Golden Gate assembly (`BsaI`, `BsmBI`, `BbsI`, `SapI`, `PaqCI`), joint productive ligation fidelity *F* across *k* four-nucleotide overhangs is computed from experimental T4 DNA ligase cycling ligation frequencies *M* [8] across all 2*k* cohesive ends present in the reaction pool:

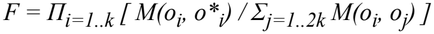

where *o*_*i*_ and *o\**_*i*_ denote the target Watson-Crick complementary 4-nt overhangs at junction *i*, explicitly capturing self-dimerization of palindromic overhangs (*o*_*i*_ *= o\**_*i*_) and G:T wobble mis-annealing. For tailed PCR oligonucleotides, standard Gibbs free energy (ΔG°_37_ = ΔH° - 310.15 · ΔS°) and melting temperature *T*_*m*_ are evaluated strictly over the 3’ template-hybridizing footprint during initial PCR cycles using SantaLucia nearest-neighbor dinucleotide parameters [9] and Owczarzy cation corrections [10] after subtracting dNTP chelation from free Mg^2+^:

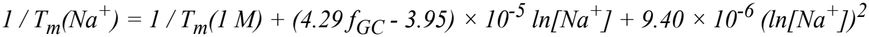

switching automatically to the divalent Mg^2+^ regime when [Mg^2+^]_free_^0.5^ / [Monovalent^+^] ≥ 0.22 [10]. Secondary hairpin and homodimer/heterodimer structures at 3’ termini are screened by dynamic programming. For post-miniprep quality control, Genetics Lab decodes big-endian Applied Biosystems ABIF 1.01 tags (`FWO_1`, `DATA9..12`, `PLOC`, `PBAS`, `PCON`) to align four-channel fluorescence waveforms and Phred base-call probabilities (*Q* = −10 log_10_ *P*_*e*_) [13] directly across circular plasmid seams. An inter-process memory bridge transfers any extant tip or reconstructed ancestral node (`MAP` or uncertainty-aware `AltAll` sequence [1]) from PhyloLab into Genetics Lab without intermediate disk serialization.

### 2.3 Asymmetric Offline Lease Governance and Client-Side Companion Utilities

To support air-gapped institutional workstations without physical USB dongles or persistent background network daemons, release v2.0.4 implements optional NIST P-256 (`secp256r1`) Elliptic Curve Digital Signature Algorithm (ECDSA-SHA256) offline lease verification [11]. Upon account synchronization, a compact signed JSON token encoding only license tier, workstation identifier, and a 30-day expiration timestamp is verified locally against an immutable public key compiled inside the ASAR bundle; zero sequence, tree, primer, or chromatogram bytes are ever transmitted. To enable cross-platform collaborators on macOS and Linux to inspect capillary traces and Type IIS junction sets under identical zero-upload guarantees, we also implemented two dependency-free ES6 browser modules enforced by strict Content Security Policy headers: an ABIF 1.01 four-channel chromatogram viewer (`/ab1-viewer/`) with physical channel-swapping trace reverse complementation, and an interactive *N×N* T4 DNA ligase overhang calculator and constrained optimizer (`/golden-gate/`).

### 2.4 Reference Validation Matrix and Empirical Benchmark Datasets

Deterministic software correctness was evaluated across 688 automated tests (653 molecular engineering unit tests and 35 phylogenetic integration tests) executed on Node.js v22 and Windows 11 x64 against independent reference implementations, including Biopython `Bio.SeqIO` v1.84 [12] for GenBank, EMBL, and binary SnapGene `.dna` feature parsing, analytical SantaLucia/Owczarzy oligonucleotide *T*_*m*_ benchmarks [9,10], and published T4 DNA ligase 4-nt overhang matrices [8]. End-to-end biological performance was benchmarked on four open CC-BY 4.0 datasets: (1) nine vertebrate mitochondrial `MT-CO1` coding sequences retrieved from NCBI RefSeq (657 bp / 219 codons across eight primates and outgroup *Mus musculus*, plus a 1,569 bp full-length hominoid alignment); (2) circular expression vector `pDEMO.gb` (2,548 bp, carrying an `NdeI/XhoI/BamHI/HindIII` polylinker, C-terminal 6×His tag, outward 202 bp `BsaI` dropout cassette TAGT/AGAG, and Dam-methylated `BclI` locus `TGATCA` at positions 946..951); (3) coding insert `test_gene.gb` (408 bp, 51.7% GC, 135 aa, harboring an internal `XhoI` site `CTCGAG` at 202..207); and (4) capillary trace `test_gene_clon_mutante.ab1` (54,761 bytes, ABIF 1.01, 520 called bases).

## 3. Results

### 3.1 Deterministic Reference Validation Across 688 Automated Tests

Across all 688 automated reference and integration tests, Haldane Lifeforms v2.0.4 passed with zero regressions (Table 1). Binary SnapGene (`.dna`) and segmented GenBank/EMBL records containing multi-exon `join(…)` coding sequences and origin-spanning circular features exhibited 100% nucleotide, strand, frame (`codon_start`), and qualifier identity with Biopython `Bio.SeqIO` [12] across repeated digestion, circular rotation, and re-export cycles. Primer melting temperatures matched analytical SantaLucia/Owczarzy predictions within ≤ 0.05 °C across monovalent and divalent cation regimes while correctly excluding non-hybridizing 5’ restriction tails from cycle-1 *T*_*m*_ calculations. In Golden Gate overhang optimization benchmarks across 6- to 10-part assemblies seeded with palindromic (`GATC`, `ATAT`), reverse-complement duplicate (GGAG/CTCC), and G:T wobble (AATG/AGTG) collisions (initial joint fidelity < 10%), constrained greedy/swap search locked vector flanks (`GGAG` and `CGCT`) and converged to 100% conflict-free orthogonal sets with joint T4 ligase fidelity ≥ 96.0% (6 junctions) and ≥ 92.0% (10 junctions). In PhyloLab integration tests, outgroup rerooting preserved 100% of unrooted bipartition support vectors (UFBoot2, SH-aLRT, gCF, sCF), and 1-byte perturbations to archived SQLite `.hgl` records deterministically triggered SHA-256 tamper rejection prior to checkpoint resumption.

**Table 1.** Quantitative verification summary of Haldane Lifeforms v2.0.4 across 688 automated unit and integration tests.

| **Subsystem** | **Tests** | **Reference Standard / Ground Truth** | **Observed Quantitative Outcome** |
|---|---|---|---|
| Circular coordinates & parsers (.gbk, EMBL, SnapGene .dna) | 248 | Biopython Bio.SeqIO v1.84 [12]; origin-0 wrap & spliced join(...) CDS invariance | 100% sequence, topology, and feature coordinate parity; exact *L*-bp mass conservation on digestion |
| Restriction, Dam/Dcm methylation & silent CDS domestication | 174 | REBASE cleavage/methylation rules; synonymous codon translation invariance | 100% detection of internal insert cuts & overlapping Dam/Dcm sites; 0 amino-acid alterations |
| 3'-footprint primer thermodynamics (*T<sub>m</sub>*, hairpin/dimer ΔG) | 136 | SantaLucia (1998) [9] & Owczarzy (2004) [10] with dNTP-chelated free Mg<sup>2+</sup> | \|Δ*T<sub>m</sub>*\| ≤ 0.05 °C vs. analytical reference; 5' tails excluded from cycle-1 annealing footprint |
| Type IIS Golden Gate T4 ligase matrix & set optimizer | 45 | Potapov et al. (2018) [8] 256×256 4-nt T4 ligase cycling frequencies | Symmetric *N*×*N* cross-reactivity; 6-part MoClo 94.2%, 8-part HiFi ≥ 98.0%, rescued collisions ≥ 96.0% |
| ABIF 1.01 4-channel Sanger decoding & circular alignment | 50 | Applied Biosystems ABIF 1.01 specification & Ewing/Green Phred scores [13] | Exact 4-channel trace mirror under reverse complement; Q20 trim & 1-bp origin-spanning variant call |
| PhyloLab runner, rerooting invariance & .hgl SHA-256 integrity | 35 | MAFFT v7.526 [2], IQ-TREE 3 [3], ASTRAL-IV [4], cryptographic digest audit | 100% split-support invariance across rerooting; 100% detection of 1-byte .hgl archive tampering |

### 3.2 Empirical Mitogenome Phylogeny, Construct Assembly, and Capillary Variant Detection

In the primate mitochondrial `MT-CO1` benchmark (Figure 1A; Table 2), codon-aware alignment in PhyloLab under Vertebrate Mitochondrial Code (NCBI Table 2) preserved all 219 reading-frame triplets without spurious internal stop codons, whereas naive nuclear-code translation misclassified conserved `TGA` tryptophan codons across all nine taxa. On the full-length 1,569 bp hominoid alignment, BIC model selection chose `TIM2+F+I` and recovered the canonical hominid topology; inspecting the internal branch uniting *Homo* and *Pan* (0.016508 substitutions/site) reported `SH-aLRT = 80.3%`, `UFBoot2 = 79.0%`, and `sCF = 33.97%` across 80.57 decisive quartet sites, illustrating how `sCF` exposes rapid-radiation site conflict invisible to consensus topology alone. Marginal empirical-Bayes ASR at internal `Node3` achieved 96.6% mean posterior probability across all sites (with 91 ambiguous sites < 0.80 explicitly tabulated for `MAP` versus `AltAll` stability comparison) and transferred into Genetics Lab in < 5 ms via the IPC memory bridge.

**Table 2.** Empirical benchmark measurements across the end-to-end mitogenome phylogeny, cloning, and Sanger QC workflow.

| **Workflow Stage** | **Benchmark Dataset** | **Model / Biochemical Parameter** | **Empirical Measurement** |
|---|---|---|---|
| Codon-aware alignment & ML tree | primates_MT-CO1 (RefSeq, 657 / 1,569 bp) | MAFFT L-INS-i (NCBI Table 2); IQ-TREE 3 TIM2+F+I (BIC) | 0 spurious internal stops; Hominini SH-aLRT 80.3%, UFBoot2 79%, sCF 33.97% |
| Marginal ancestral reconstruction | Internal hominid ancestor (Node3) | Empirical-Bayes marginal ASR (MAP & AltAll) | 96.6% mean site posterior; < 5 ms IPC transfer to Genetics Lab |
| Restriction & methylation audit | pDEMO.gb (2,548 bp) + test_gene.gb (408 bp) | Polylinker screening + *E. coli* Dam/Dcm overlap rules | 3 XhoI pairs rejected (cut 202..207); BclI flagged Dam-blocked (946..951) |
| Directional cloning & primer *T<sub>m</sub>* | BamHI + HindIII / Type IIS BsaI | 3'-footprint SantaLucia/Owczarzy; Potapov T4 matrix | 2,942 bp product; Fwd/Rev 3' *T<sub>m</sub>* = 64.3 / 64.5 °C (Δ*T<sub>m</sub>* = 0.2 °C); 0 dimer blocks |
| 4-channel Sanger .ab1 QC | test_gene_clon_mutante.ab1 (520 bp, ABIF 1.01) | Origin-spanning alignment + Phred Q filter | 99.81% identity; 94.2% ≥ Q30; isolated c.173G>A (p.Cys58Tyr) at Phred Q44 |

**Figure 1.**
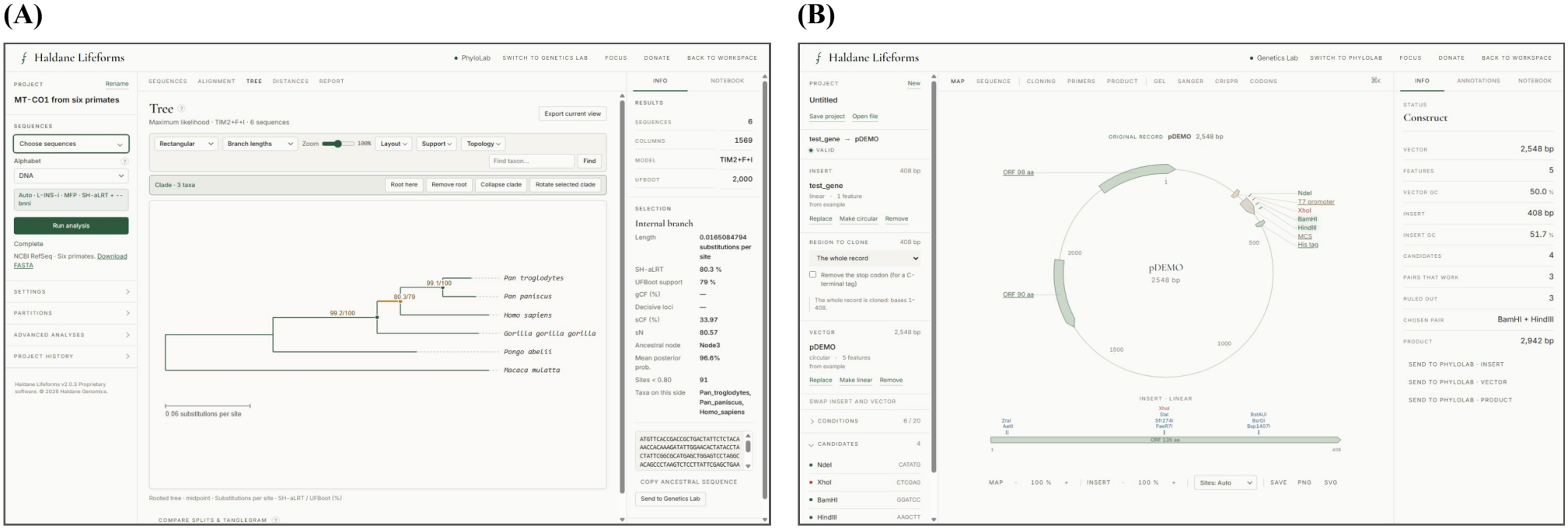
Empirical benchmark runs in Haldane Lifeforms v2.0.4. (A) Haldane PhyloLab maximum-likelihood tree of primate mitochondrial `MT-CO1` sequences (1,569 bp, `TIM2+F+I`), displaying branch concordance metrics (SH-aLRT 80.3%, UFBoot2 79%, sCF 33.97%) and empirical-Bayes marginal ASR posterior inspection at internal `Node3` (96.6% mean posterior probability). (B) Genetics Lab circular vector workspace for `pDEMO` (2,548 bp) and coding insert `test_gene` (408 bp), highlighting automated rejection of internal `XhoI` cleavage and selection of directional pair `BamHI + HindIII` (2,942 bp construct).

In the molecular cloning and capillary verification benchmark (Figure 1B; Table 2), screening the four polylinker enzymes of `pDEMO` (`NdeI`, `XhoI`, `BamHI`, `HindIII`) against `test_gene` automatically disqualified three candidate pairs due to internal `XhoI` cleavage within `test_gene` at 202..207 and flagged Dam methylation overlap (`GATC`) blocking `BclI` at vector coordinates 946..951. Selecting directional pair `BamHI + HindIII` yielded 5’-tailed primers (Forward 5’-GCGGCGGGATCCATGCGCCCAGACTTGGAC-3’, 3’ *T*_*m*_ = 64.3 °C; Reverse 5’-GCGGCGAAGCTTTTAAGCCCGGCGTGTGG-3’, 3’ *T*_*m*_= 64.5 °C; terminal dimer ΔG > −6.0 kcal/mol) generating an in-frame 2,942 bp circular construct. Parallel Type IIS `BsaI` digestion excised the 202 bp dropout cassette to expose vector overhangs `TAGT` and `AGAG` (2,346 bp receptor backbone, 0 internal insert `BsaI` sites). Finally, aligning the 520 bp four-channel capillary trace `test_gene_clon_mutante.ab1` (mean Phred 41.1; 94.2% bases ≥ Q30; Q20 clean window 498 bp) across the circular 2,942 bp reference yielded 99.81% sequence identity with zero low-quality tail false positives and pinpointed a single high-confidence missense mutation at read peak 205 (plasmid coordinate 2,706; `c.173G>A`, Phred Q44, *P*_*e*_ = 3.98 × 10^−5^, A-channel intensity > 1,000 RFU, G-channel 0 RFU), converting codon 58 from `TGC` (Cys) to `TAC` (Tyr) (`p.Cys58Tyr`).

## 4. Discussion

Consolidating phylogenetic inference and molecular construct engineering inside a single local memory space eliminates manual FASTA/Newick copy-paste transitions that routinely corrupt reading frames, strand orientations, and provenance records. Two design choices proved critical in practice. First, auditing restriction enzymes, methylation blocks, primer 3’-footprints, and 2*k*-pool T4 DNA ligase cross-reactivities explicitly—reporting the exact biochemical reason why each rejected enzyme pair or non-orthogonal 4-nt overhang fails rather than silently hiding candidates—prevents costly wet-bench ligation failures. Second, storing complete phylogenetic executions in SHA-256-verified SQLite `.hgl` containers alongside ECDSA P-256 offline workstation leases satisfies strict hospital, academic, and industrial data-governance requirements without sacrificing reproducibility.

Current limitations define clear directions for future releases. The native desktop supervisor v2.0.4 targets 64-bit Windows 10 and Windows 11 workstations (macOS and Linux desktop builds are planned, while cross-platform trace and Golden Gate inspection are currently served by the zero-upload browser modules `/ab1-viewer/` and `/golden-gate/`). Desktop PhyloLab runs are intentionally bounded at 5,000 sequences and 200 partitions to preserve responsive local RAM allocation, and Genetics Lab focuses on construct design and capillary verification rather than multi-sample LIMS inventory management.

## Data and Software Availability

Haldane Lifeforms v2.0.4 for Windows 10/11 (x64) is freely available for academic and non-profit research via Microsoft Store (https://apps.microsoft.com/detail/9NQK649KJ2ZL ; CLI: `winget install --id 9NQK649KJ2ZL --source msstore`) and documented at https://haldanegenomics.com/en/lifeforms-docs. Client-side zero-upload companion tools are freely accessible without registration at https://haldanegenomics.com/ab1-viewer/ and https://haldanegenomics.com/golden-gate/. All four empirical validation datasets (`primates_MT-CO1.fasta`, `pDEMO.gb`, `test_gene.gb`, and `test_gene_clon_mutante.ab1`, released under CC-BY 4.0) and archival documentation are permanently deposited at Zenodo (https://doi.org/10.5281/zenodo.24986661) and https://haldanegenomics.com/en/molecular-biology-phylogenetics-lab-practical.

## Author Contributions

S.R.J. conceived the unified architecture, implemented the desktop process supervisor, molecular cloning algorithms, and browser modules, and wrote the manuscript. T.Q. validated the biological engineering models, designed and audited restriction, Type IIS Golden Gate, and Sanger chromatogram verification benchmarks, and revised the manuscript.

## Competing Interests

S.R.J. and T.Q. are researchers at Haldane Genomics, developer of Haldane Lifeforms (distributed free of charge for academic and educational use; commercial workstation licenses are offered for for-profit biotechnology R&D).

---

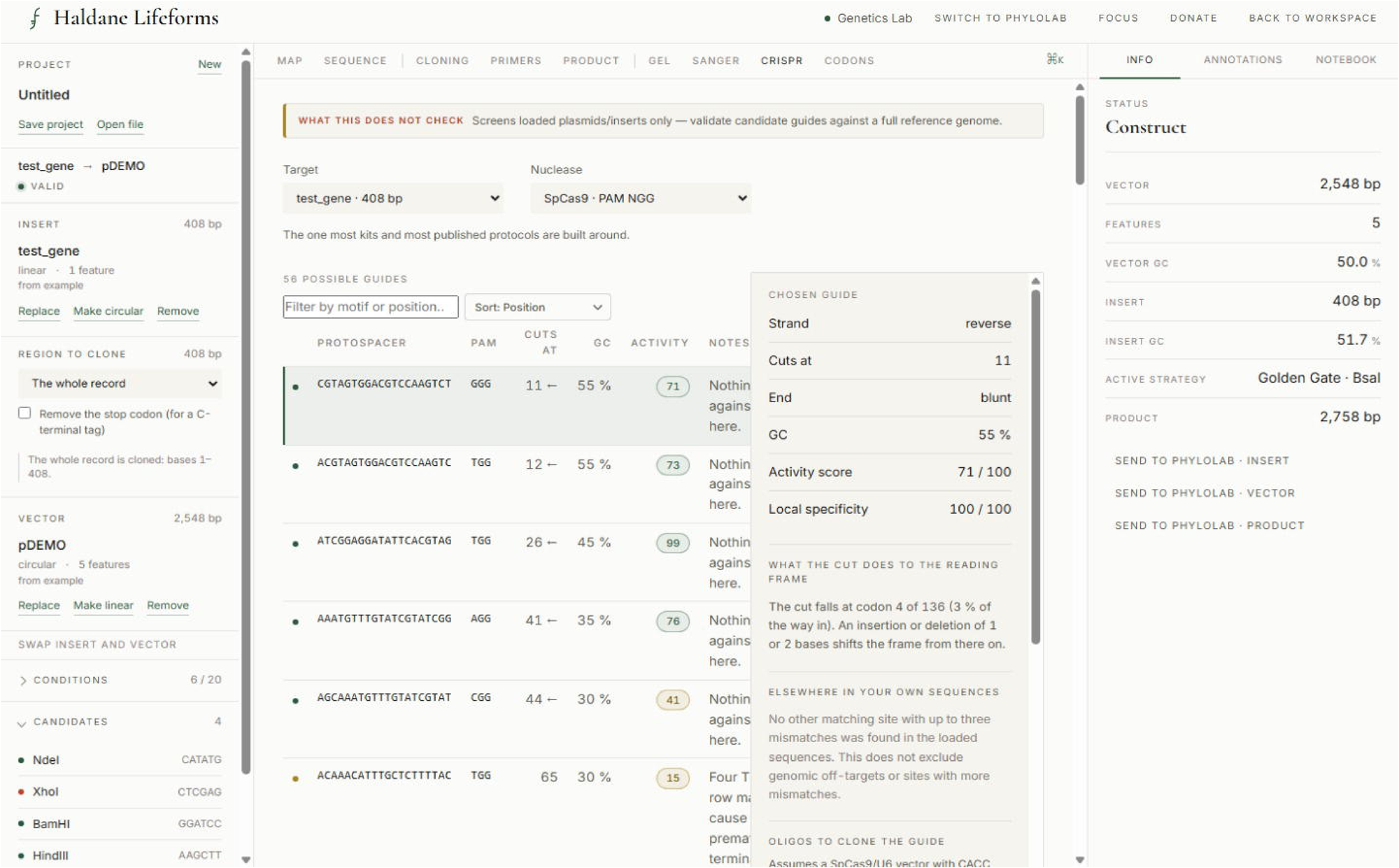

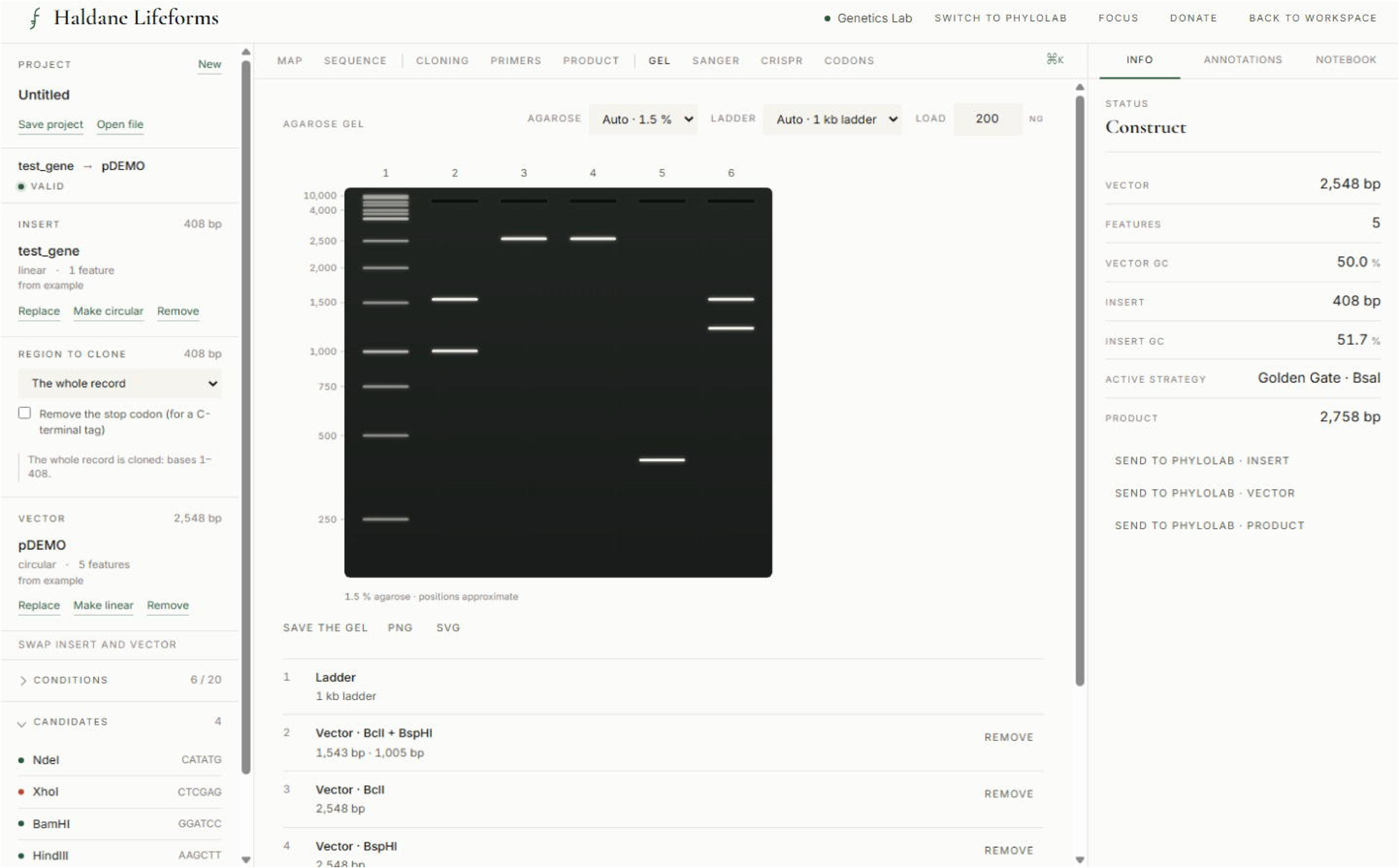

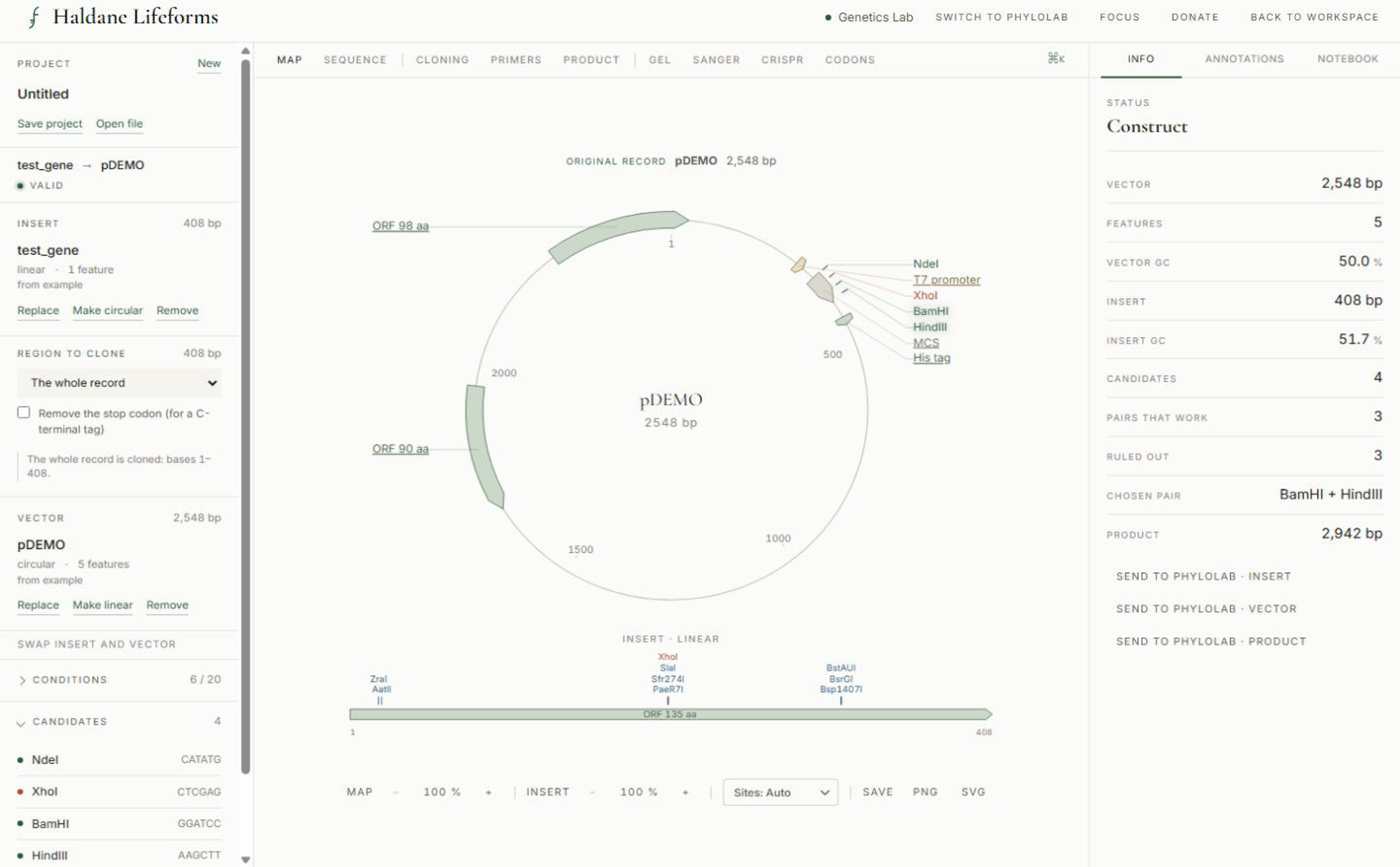

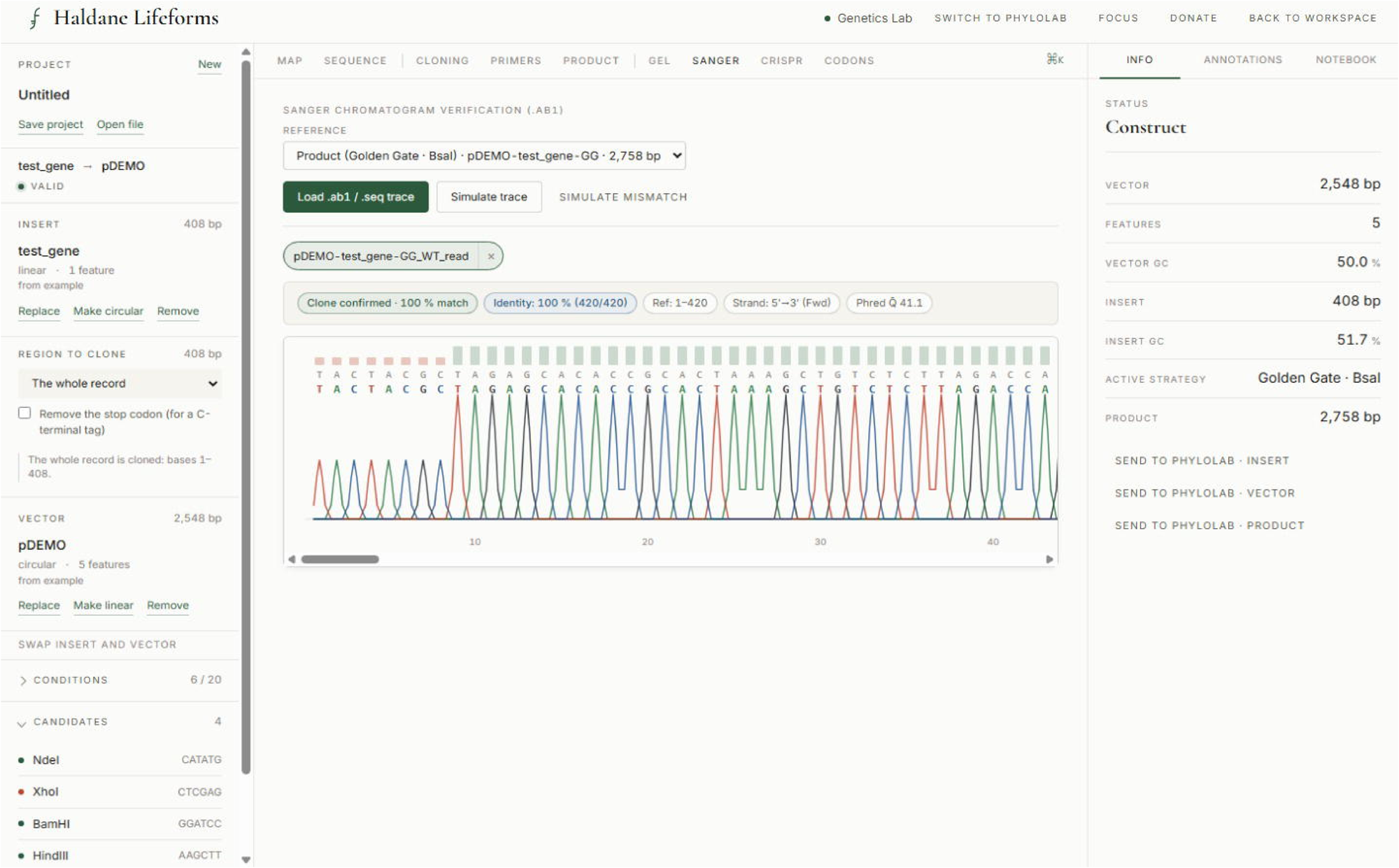

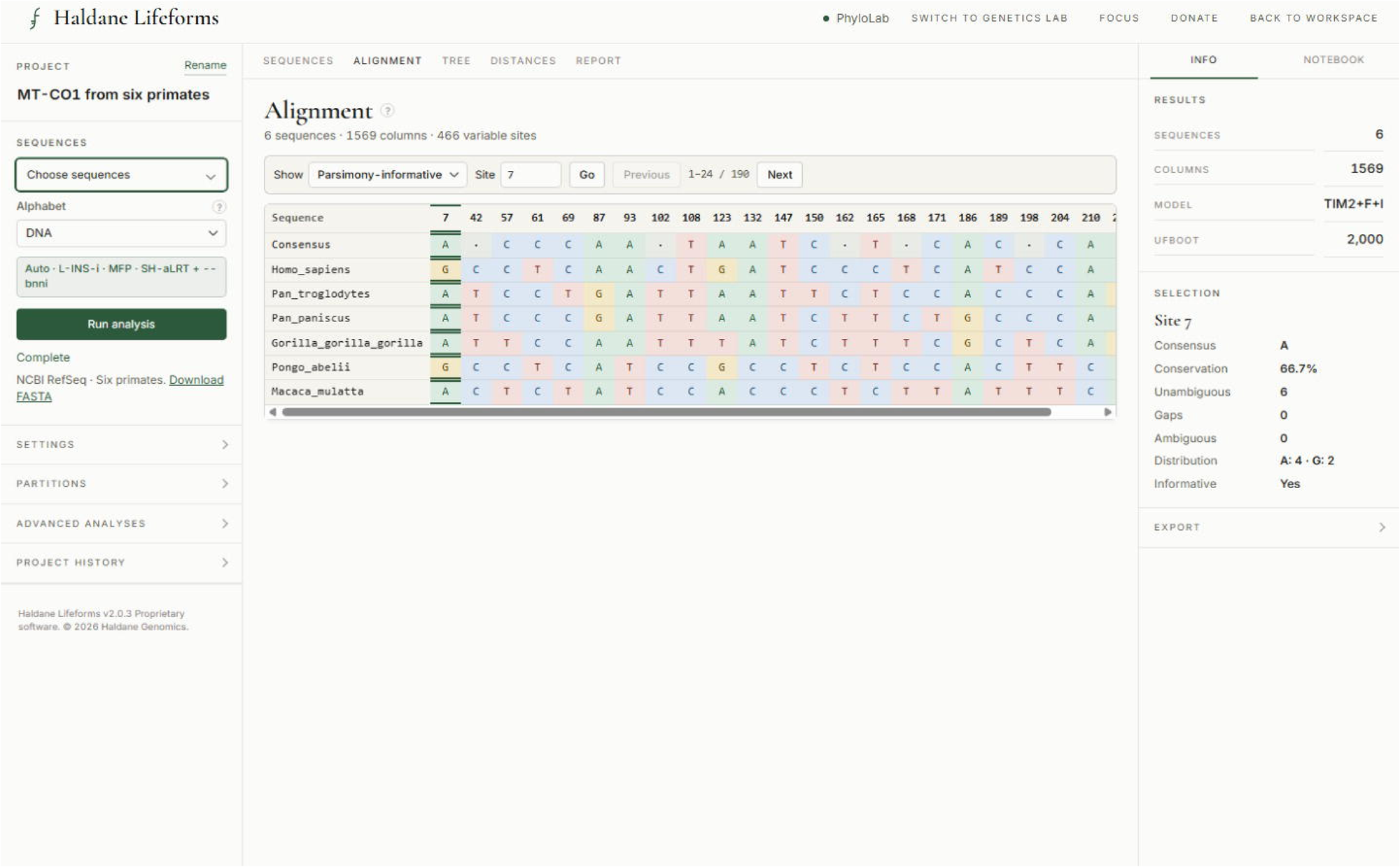

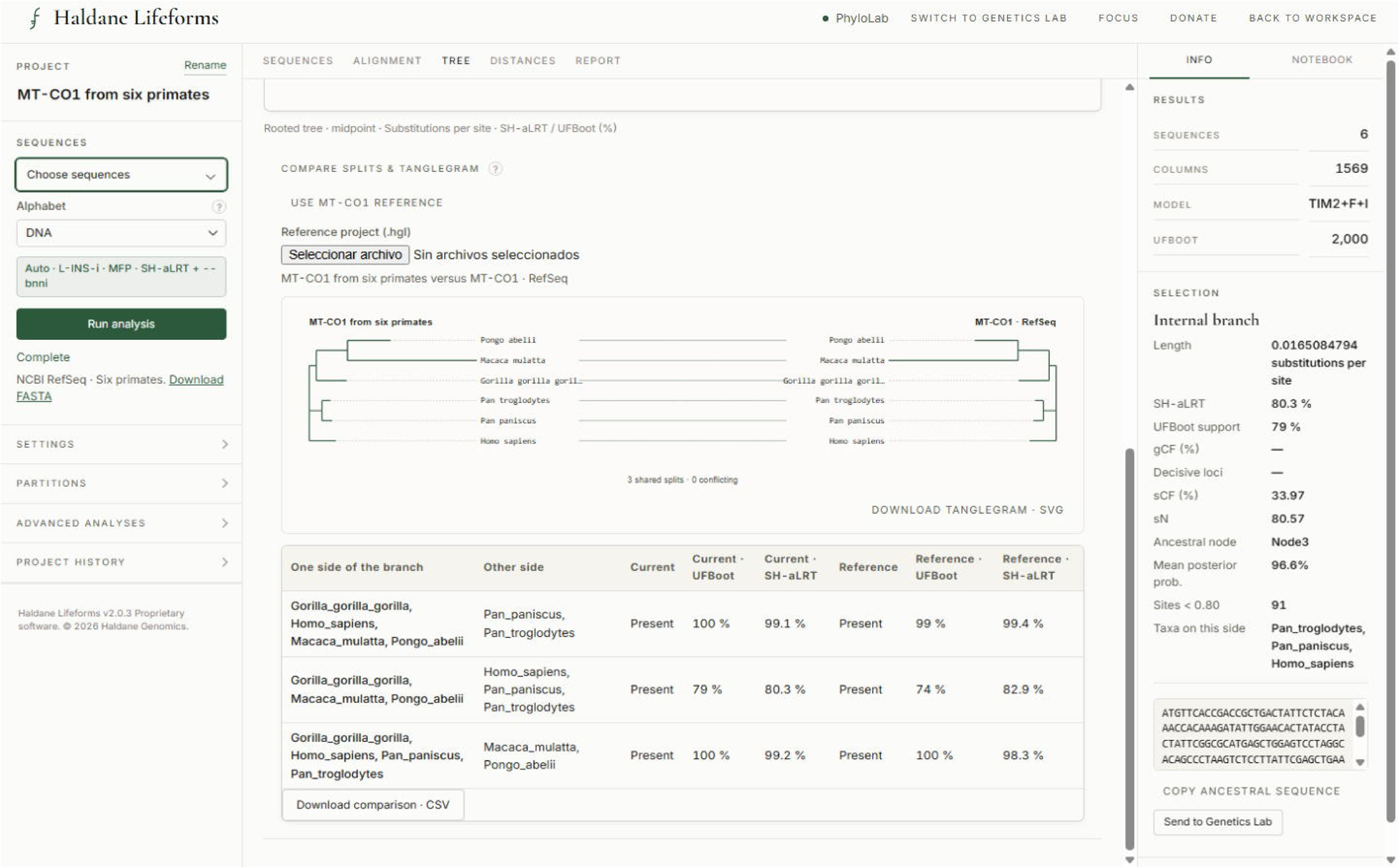

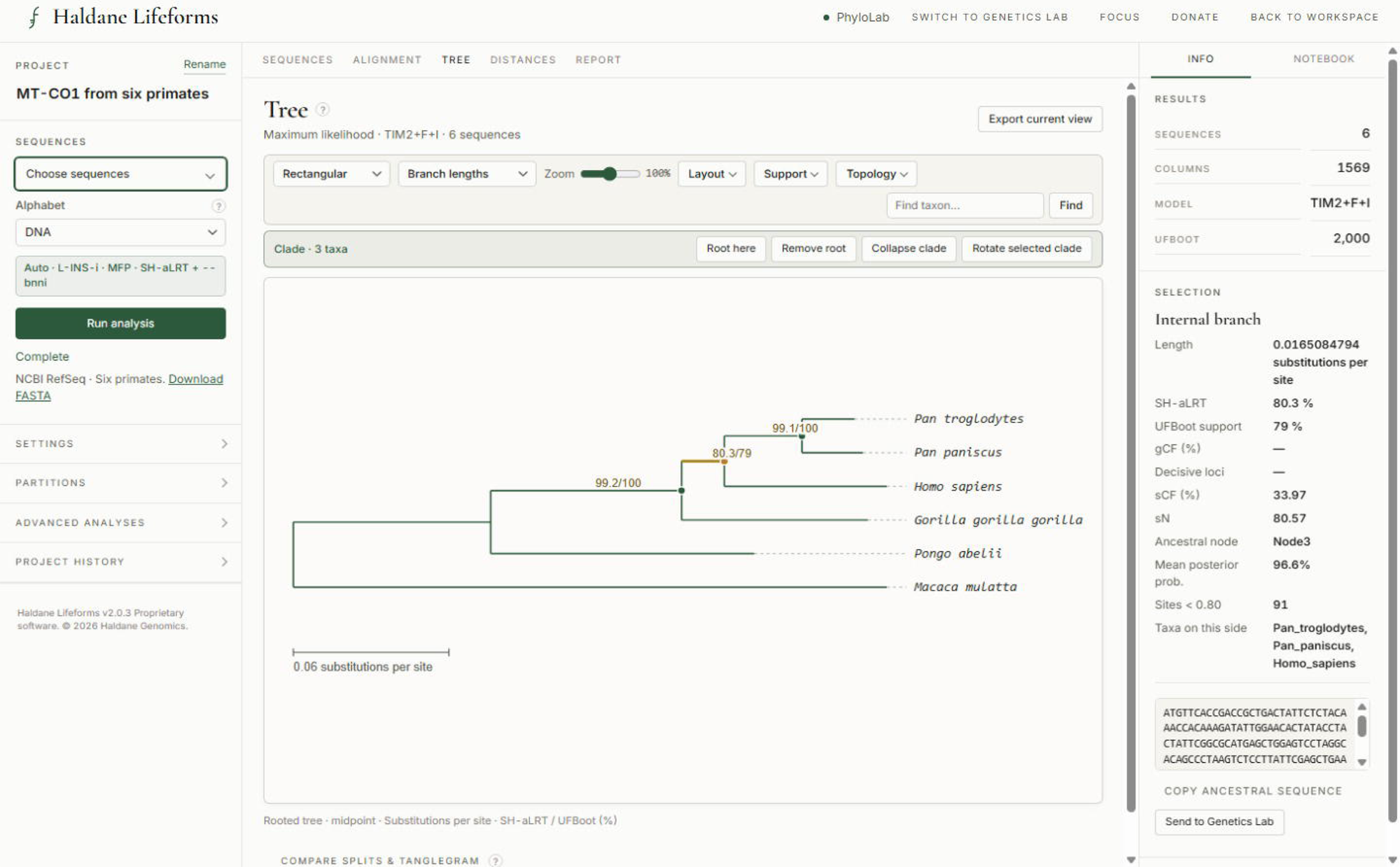

## Notes

https://haldanegenomics.com/lifeforms

### Competing Interest Statement

The authors have declared no competing interest.

